# Transcription affects Argonaute-mediated DNA interference

**DOI:** 10.64898/2026.11.30.770146

**Authors:** Baira Godneeva, Vladimir Panteleev, Yana Raeva, Andrey Kulbachinskiy, Daria Gelfenbein

## Abstract

Prokaryotic Argonautes (pAgos) are guide-dependent endonucleases that provide defense against invaders, such as phages and plasmids. In contrast to eukaryotic Argonautes involved in RNA interference, most active pAgo nucleases utilize DNA guides to process DNA targets. In addition to invaders, active pAgos can also target own genome, thus affecting DNA replication, repair and recombination. Host DNA processing by pAgos can be induced by homologous plasmid sequences, generating DNA guides further loaded into pAgos for chromosome targeting. Such DNA interference can potentially affect host viability and can be used for genome editing. However, the factors affecting the efficiency of DNA interference remain poorly understood. Here, we used *Clostridium butiricum* CbAgo to study the effect of plasmid transcription on DNA interference. We designed several plasmids with controlled expression of the *lacI* gene homologous to the chromosome and performed analysis of guide DNAs loaded into CbAgo under conditions of differential *lacI* expression (none, sense, or two-sided transcription). Sequencing of CbAgo-bound guide DNAs showed that the processing of the genomic *lacI* region, and therefore the efficiency of DNA interference, was substantially increased when the plasmid copy of *lacI* was transcribed in the sense direction or bidirectionally. We propose that transcription may facilitate targeting of the homologous locus in the chromosome. This finding may be useful for pAgo-based DNA manipulation technologies.

**Highlights:**

- Plasmid reporter allows to study DNA interference
- Strong plasmid transcription decreases plasmid processing by Argonaute
- Plasmid locus transcription enhance processing of homology genome region by Argonaute

## Introduction

Argonaute proteins are widespread across all domains of life, playing important roles in the regulation of gene expression and in counteracting invading genetic elements (1, 2). Argonautes use short nucleic acid guides to bind and cleave complementary nucleic acids, a principle similar to that of CRISPR-Cas nucleases (3, 4). While eukaryotic Argonautes bind RNA guides and recognize RNA targets during RNA interference, prokaryotic Argonautes (pAgos) can utilize various combinations of RNA and DNA as guides and targets, depending on the protein (5-9). Full-length active Argonautes consist of six domains (N, L1, PAZ, L2, MID, and PIWI), contain an RNaseH-like nuclease site in the PIWI domain, and cleave the target between the 10^th^ and 11^th^ nucleotides from the 5’-end of the guide (3, 10, 11). Recently, pAgos were shown to act as components of prokaryotic immune systems, preventing viral infection and affecting transformation efficiency and plasmid elimination (9, 12-15).

The majority of studied active pAgos are DNA-guided DNA endonucleases that cleave ssDNA but are less efficient with dsDNA substrates *in vitro* (9, 16-19). At the same time, some proteins, including PfAgo from *Pyrococcus furiosus*, can target dsDNA at elevated temperatures, enabling their use for molecular cloning (20). Furthermore, some pAgos, such as TtAgo from *Thermus thermophilus* and CbAgo from *Clostridium butiricum*, can perform nonspecific guide-independent degradation of dsDNA, termed “chopping” (16, 17, 21). This activity may be necessary for biogenesis of guide molecules, by initiating processing of invader DNA elements inside cells.

DNA-targeting pAgos have found their use in multiple biotechnological applications based on specific nucleic acids recognition, including detection of nucleic acids and their modifications, DNA manipulation *in vitro* and *in vivo*, and genome editing in bacteria (reviewed in (22-24). The well-studied examples of active pAgos that have been adopted for biotechnology, include TtAgo (25, 26), PfAgo (20, 27, 28), and CbAgo (16, 29, 30).

CbAgo is one of the first characterized pAgos from mesophilic bacteria, active at physiological temperatures. It was shown to act as DNA-guided DNA nuclease *in vitro* and to protect bacterial cells from invader elements (16, 17). Analysis of guide DNAs co-purified with CbAgo during its expression in *E. coli* showed that it preferentially targets plasmids, phages, and also several sites in the host chromosome (12). In particular, the distribution of CbAgo-associated small DNAs along the *E. coli* genome revealed peaks corresponding to the *ter* sites and, surprisingly, to the regions of homology between plasmid and chromosomal DNA (12, 13, 29). Such processing of genomic loci complementary to plasmid DNA, called DNA interference, is likely mediated by CbAgo loaded with plasmid-derived guides that direct it to the complementary chromosomal region (12). The DNA repair machinery, including the RecBCD nuclease-helicase, additionally processes DNA incisions generated by CbAgo, providing strand-specific generation of new guides. Processing of double-strand breaks (DSBs) by the RecBCD complex stops at Chi-sites surrounding this region in the proper orientation and makes the DNA interference peak much wider than the plasmid homology locus (12, 13).

CbAgo-mediated DNA interference was used to develop a gene-editing technology in *E. coli* based on recombination between homologous plasmid and chromosomal target sequences (29, 31). It was shown that to induce DNA interference, the length the plasmid-encoded homology region should be at least 0.5 kb, and that inducible DSBs within the plasmid homology locus could enhance DNA interference due to more efficient guide generation (29). Thus, studying the mechanisms of DNA interference and methods for enhancing it would be beneficial for genetic technologies based on pAgo proteins.

In this study, we analysed the effect of transcription of a plasmid-encoded *lacI* gene on the efficiency of DNA interference with the homologous chromosomal locus. We inferred that transcription could stimulate biogenesis of plasmid-derived guides for CbAgo, either by promoting DNA melting or by inducing replication-transcription collisions and generating DSBs in plasmid DNA. We found that transcription of the plasmid *lacI* gene indeed increased processing of the homologous chromosomal locus. Surprisingly, however, this could not be explained by increased processing of plasmid DNAs, rather suggesting an RNA-mediated mechanism of DNA processing.

## Results

### Design of interfering plasmids with differential expression of the *lacI* gene

To study the effect of plasmid homology locus transcription on DNA interference, we designed several plasmids expressing CbAgo and containing the *lacI* gene with various levels of transcription (Fig. 1A). The pBAD-based plasmids contained several genes: β lactamase (under a weak constitutive promoter), CbAgo (under an inducible arabinose promoter), *araC* (a 1 kb gene with homology to the chromosome at positions 70387-71265, under a weak constitutive promoter, and *lacI* (a 1 kb gene with homology to the chromosome at positions 366428-367510, with an optional constitutive promoter). The *araC* gene was previous shown to induce DNA interference with the chromosomal copy of *araC* and was therefore used as an internal control (12). To avoid transcription of the plasmid *lacI* locus from external promoters, we introduced double strong transcription terminators (BBa and t0) at each side of the *lacI* gene. The control plasmid (C) did not encode the *lacI* gene, and was used as a reference to calculate background levels of genomic *lacI* expression and chromosomal DNA processing in this locus in the absence of DNA interference (Fig. 1A). The S-A- plasmid contained *lacI* without surrounding promoters. The S+A- plasmid contained a strong T7A1 promoter in the sense orientation relative to *lacI*, allowing synthesis of RNA corresponding to the genomic copy of *lacI*, but without the SD sequence and the start codon to prevent its translation. Finally, the S+A+ plasmid contained a T7A1 promoter in the direct orientation and a P5N25 promoter in the reverse orientation, producing sense and antisense *lacI* RNAs during convergent transcription.

**Figure 1.**
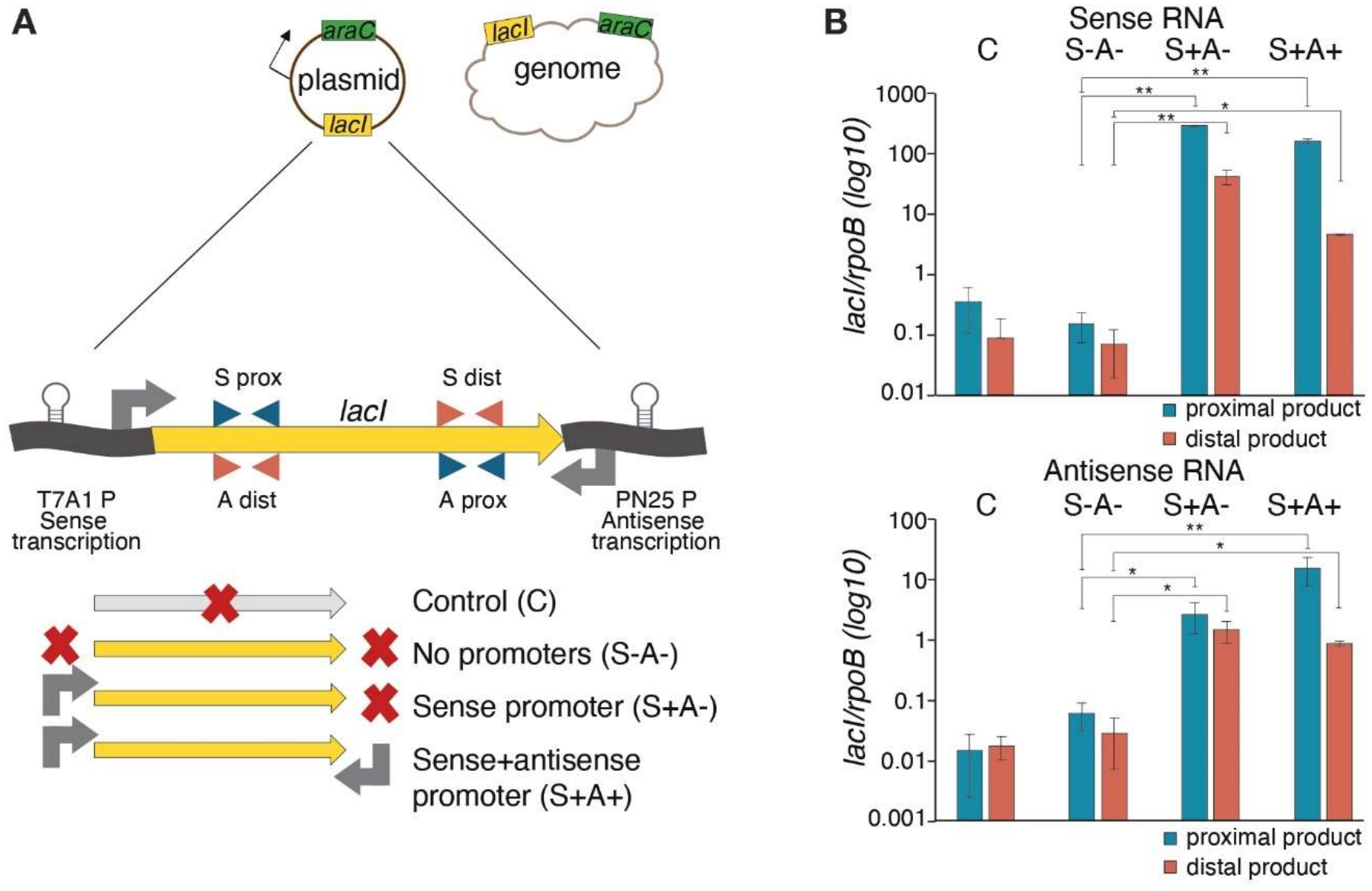
Plasmids used to study the effects of transcription on DNA interference. A. Scheme of the interfering locus. The plasmids were constructed based on the pBAD_CbAgo vector, containing the *araC* and *lacI* genes (each approximately 1 kb). The host *E. coli* K-12 MG1655 strain carries one chromosomal copy of each gene (top panel). The region of interest (*lacI* gene) is enlarged. The control plasmid lacks this region (C). The S-A- plasmid contains a nontranscribed *lacI* gene, surrounded by double terminators. The S+A- plasmid contains the T7A1 promoter that activates sense transcription, while the S+A+ plasmid additionally contains the antisense promoter T5N25. Arrows indicate the direction of transcription. Blue and red triangles correspond to the promoter-proximal and promoter-distal qPCR regions, respectively. B. Strand-specific real-time RT-PCR of the *lacI* gene, measuring the amount of sense (top) and antisense (bottom) RNA. Blue and red columns correspond to the promoter-proximal and promoter-distal RNA, respectively, for each promoter.

*E. coli* MG1655 was transformed with each of the plasmids and grown in liquid cultures with induced CbAgo expression. Each culture was then divided into several samples for analysis of plasmid DNA content, the levels of RNA transcription and CbAgo expression.

First, we measured the levels of *lacI* transcription in each of the strains by real-time qPCR of total RNA samples. To determine the levels of sense and antisense RNA, we used strand-specific primers for cDNA synthesis, followed by PCR with primers corresponding to two *lacI* regions, proximal and distal relative to each promoter (scheme in Fig. 1A). This analysis allowed to detect short and long sense and antisense transcripts separately. We confirmed that the S-A-plasmid lacking promoters around *lacI* was not efficiently expressed in the sense or antisense orientation, since its *lacI* RNA levels (in both proximal and distal regions) were comparable the control plasmid (C) lacking *lacI* (Fig. 1B). The remaining background level of RNA likely corresponded to transcription of the genomic copy of *lacI*.

The presence of the T7A1 promoter in the direct orientation (S+A-) increased the amount of *lacI* RNA by more than three orders of magnitude. The amount of promoter-proximal RNA was 10 times higher than that of distal transcript probably due to premature transcription termination in the absence of translation (Fig. 1B, top). Notably, we also observed an increase in the amount of antisense RNA in the S+A- samples by more than two orders of magnitude, even in the absence of the antisense promoter (Fig. 1B, bottom). Similarly to the sense transcription, the amount of PN25-proximal transcript was ∼10-times higher than the amount of distal transcript. The observed stimulation of antisense RNA synthesis may be explained by the reversal of RNA polymerase after termination of the sense transcription (see Discussion).

In the case of the vector with direct and reverse promoters around the *lacI* gene (S+A+), the levels of sense RNA were increased ∼2-fold for the 5’-proximal region and ∼10-fold in the 5’-distal region relative to the S+A- vector (Fig. 1B). The stronger effects of antisense transcription on the distal sense transcript were probably due to head-to-head RNA polymerase collisions. The amount of P5N25-proximal antisense RNA product was ∼6-times higher than in its absence (compare S+A+ and S+A- in the lower panel in Fig. 1B), but the quantity of distal antisense RNA was not increased, likely due to collisions with the sense promoter.

We therefore conclude that the designed plasmids allow differential expression of the *lacI* gene in the sense and antisense direction, although the level of antisense RNA is lower and it cannot be controlled fully independently of sense transcription.

To compare expression of the other plasmid genes depending on the presence of terminators and promoters in the *lacI* locus, we obtained cDNA from total RNA samples using a nonspecific N6 primer and measured the quantity of all plasmid RNAs by qPCR. In agreement with the qPCR data obtained with gene-specific cDNA, the levels of *lacI* transcription were strongly increased in the S+A- and S+A+ vectors (Fig. 2A, top). As expected, expression of *araC* and β-lactamase was constant across all samples, exceeding *rpoB* RNA levels by 3-9 times and 17-53 times, respectively (Fig. 2A, bottom and Fig. S1A, left). Arabinose-induced CbAgo expression was 2-3 orders higher than *rpoB* gene expression (Fig. S1A, right). Interestingly, we observed a significant drop in the amount of CbAgo mRNA in cells transformed with the S-A- plasmid but not in the other samples (Fig. S1A, right). However, the amounts of the CbAgo protein measured by Western blotting were comparable in all analyzed cultures (Fig. S1B).

**Figure 2.**
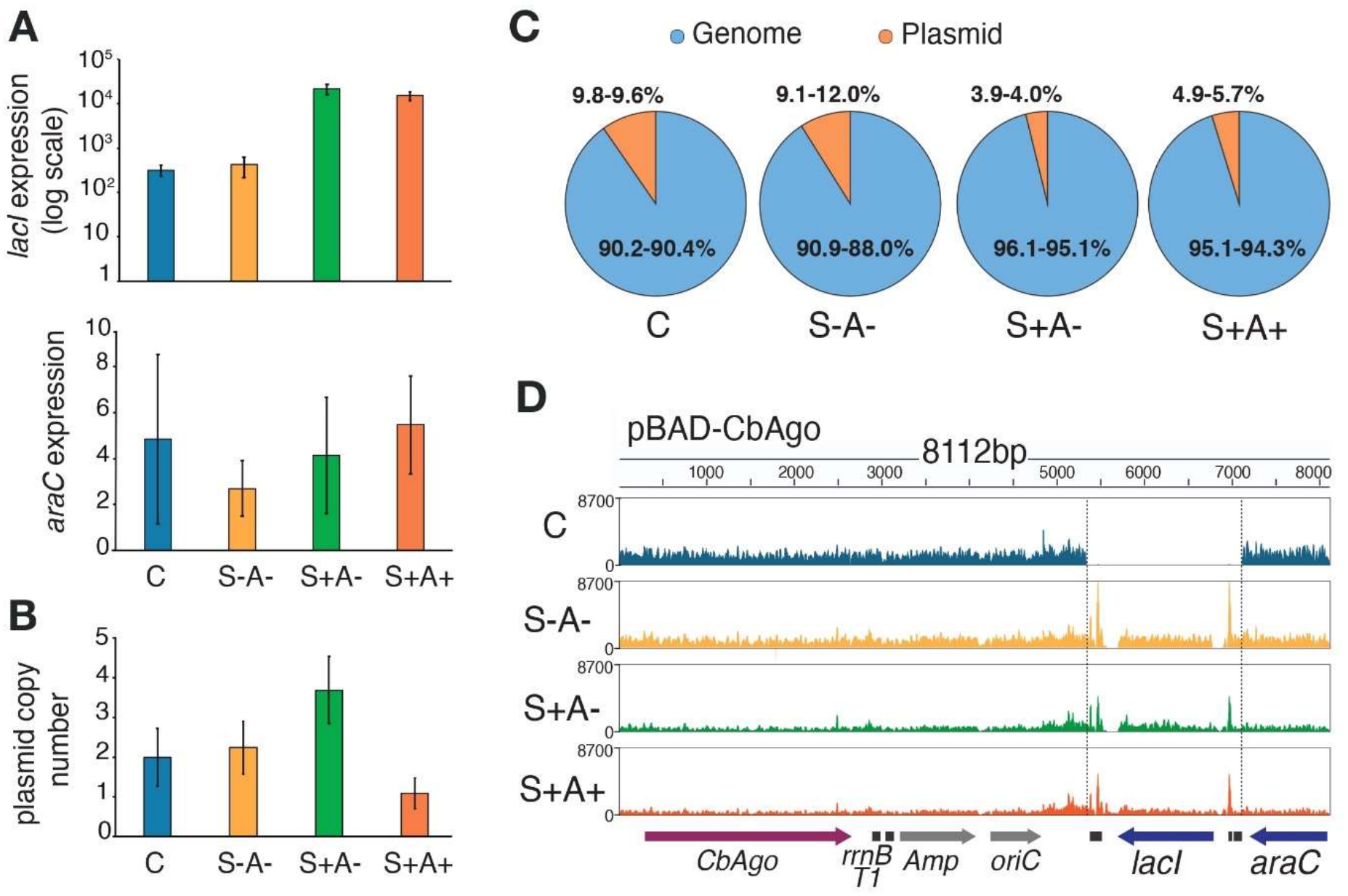
Plasmid analysis in samples with DNA interference. A. *AraC* and *lacI* transcription measured by real-time RT-PCR. B. Relative plasmid copy number measured by real-time PCR of the *CbAgo* gene normalized to the 23S rDNA gene. C. Fractions of CbAgo-associated small DNAs mapped to the expression plasmid and the chromosome. Plasmid-derived reads are colored orange, genome-derived reads are colored blue. D. Distribution of CbAgo-associated small DNAs on the plasmid map, visualized by IGV. Gene positions are shown by arrows, terminators are shown in black.

### Effects of *lacI* transcription on plasmid processing by CbAgo

Next, we analyzed possible effects the *lacI* transcription on the amount and integrity of plasmid DNA.. We purified total DNA from the *E. coli* cultures and used real-time qPCR to measure the plasmid copy number across all samples (Fig. 2B). For normalization of plasmid DNA relative to the chromosome, we used primers corresponding to the plasmid CbAgo gene or β-lactamase and to the chromosomal 23S rDNA gene. We found almost equal amounts of plasmid DNA in all samples, although some variation was observed: the amounts of the S+A- and S+A+ plasmids were slightly higher and lower, respectively, relative to the C and S-A- plasmids (Fig. 2B). The plasmid copy numbers were lower than expected for plasmids with a pBR322 *ori* (32), possibly because CbAgo acts as an anti-plasmid factor (12). The plasmid integrity depending on *lacI* expression was also visualized using agarose gel electrophoresis of total DNA (Fig. S1C); no differences were observed between the samples without and with *lacI* transcription. We therefore conclude that the presence and expression of *lacI* did not strongly affect the amount of plasmid in cells.

To compare biogenesis of guide DNAs bound to CbAgo in the analyzed strains, we purified and sequenced CbAgo-associated small DNAs, and mapped them to the genome and the plasmid. Calculation of the relative amounts of plasmid-derived and chromosomal guides showed that in all samples CbAgo was enriched with plasmid-derived DNA fragments (1.9-5.8-fold relative to the numbers expected in the case of unbiased loading of plasmid and chromosomal guides into CbAgo) (Fig. 2C). In the absence of the plasmid copy of the *lacI* gene, or in the absence of transcription of the plasmid-encoded *lacI*, the amount of CbAgo guides generated from the plasmid was twice as high compared with samples in which plasmid *lacI* was transcribed in one or both directions. Specifically, 9.8%, 9.1%, 3.9%, 4.9% of guides came from the plasmids in the absence of *lacI* (C), in the absence of *lacI* transcription (S-A-), with sense transcription of *lacI* (S+A-), and with bidirectional transcription (S+A+), respectively.

Visualization of the distribution of CbAgo-associated guides along the plasmid sequence showed that plasmid DNA was processed almost uniformly. The only exception was two peaks around the transcription terminators flanking *lacI*, which could possibly be explained by increased processing of palindromic DNA by CbAgo (Fig. 2D, S2). We also observed a higher plasmid coverage for both control samples (without *lacI* and without *lacI* expression) (Fig. 2D, S2), consistent with the higher fraction of small DNAs mapped to the plasmid in these samples (Fig. 2C). We conclude that *lacI* expression decreased CbAgo loading with plasmid-derived guides, but that no changes in the amounts of *lacI*-specific small DNAs were induced by transcription.

### *LacI* transcription increases DNA interference

Finally, to elucidate whether the plasmid *lacI* transcription has any effect on the efficiency of DNA interference between the plasmid and chromosomal DNA, we examined the distribution of CbAgo-associated small DNAs across the host cell genome. The observed pattern was similar to that described previously, with major peaks at the plasmid homology loci (*araC, lacI*) and replication terminators (*terA* and *terC* sites) (12, 29) (Fig. 3A, Fig. S3). In addition, increased processing of chromosomal DNA was observed at the rDNA operons and around the origin of replication (*oriC*). Similar distribution of small DNAs was observed in two independent biological replicates (Fig. S3).

**Figure 3.**
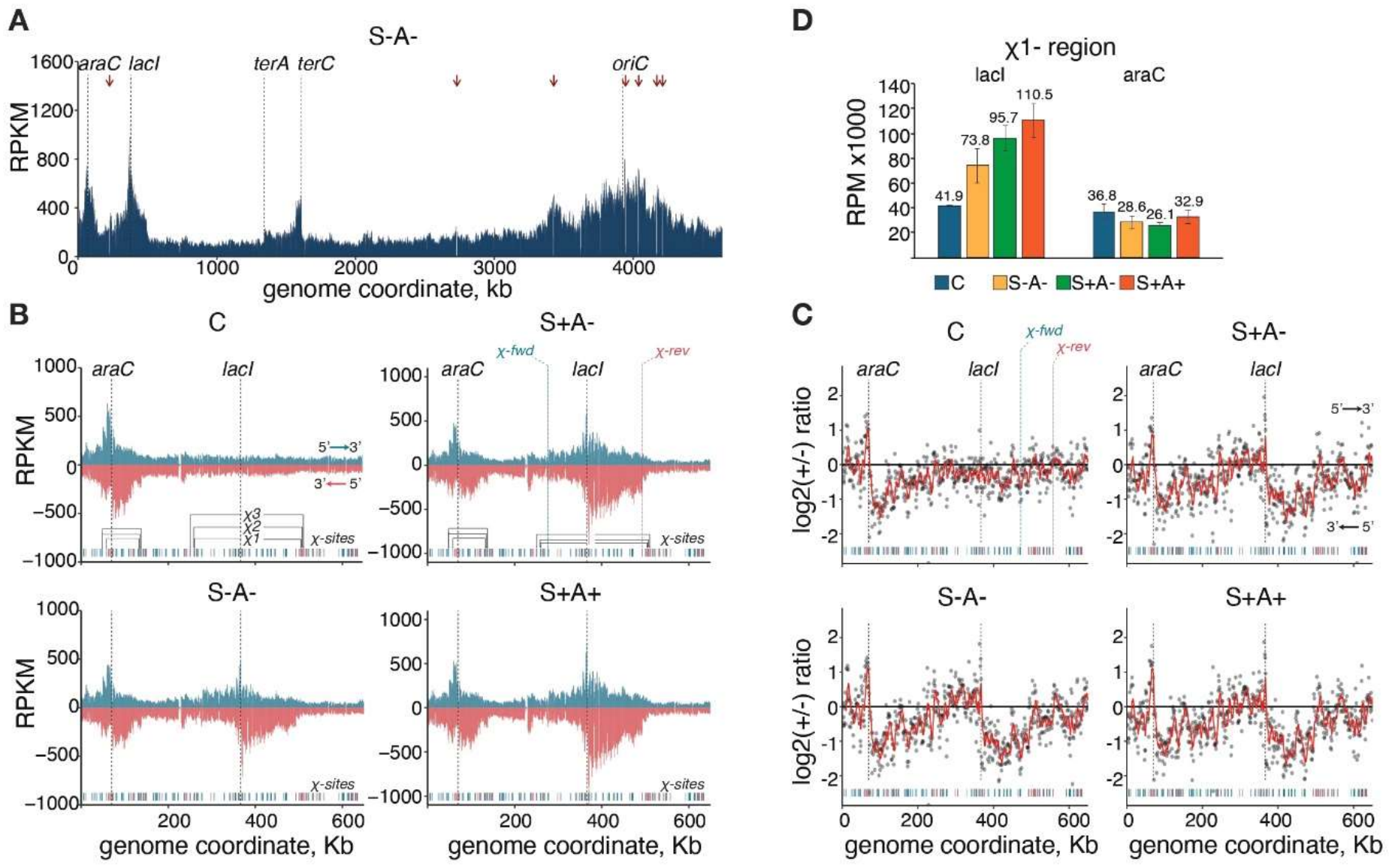
Distribution of CbAgo-associated small DNAs depending on the plasmid *lacI* transcription. A. Distribution of CbAgo-associated small DNAs across the *E. coli* chromosome for the expression plasmid containing nontranscribed *lacI* (S-A-). OriC, ter-sites, and the *lacI* and *araC* genes are indicated; rRNA operons are marked by red arrows. B. Enlarged view of CbAgo-associated small DNAs from all samples (replica 1, see Fig. S3 for replica 2), mapped to the *E. coli* chromosome, showing two DNA interference peaks corresponding to the *araC* and *lacI* genes. Reads from the plus and minus DNA strands are shown in blue-green and red, respectively. Chi sites are shown with the same colors depending on their orientation. Three intervals between pairs of Chi sites surrounding the *araC* and *lacI* loci are indicated. C. Log2 ratio of CbAgo-associated small DNAs derived from the plus and minus DNA strands inside the 0-600 kb region of the *E. coli* chromosome. D. Number of small DNA reads between three selected pairs of Chi-sites for the *araC* and *lacI* gene regions. Averages and individual values from the two replicas.

We further focused on detailed analysis of the *araC* and *lacI* loci (Fig. 3B). The *araC* and *lacI* genes are approximately 1 kb in size (879 and 1073 bp, respectively), while the guide DNA peaks around these genes are much wider and span tens of kilobases. Both genes are located far from genomic *ori* and *ter* sites, so the observed peaks of small DNA reads above the baseline appear as the result of DNA interference. The *lacI* peak was absent in cells transformed with the plasmid lacking *lacI* (Fig. 3B, Fig. S3, the C samples) but was clearly visible in the remaining three samples (S-A-, S+A- and S+A+).

Previously, we showed that targeting of genomic DNA loci by pAgos during DNA interference involves formation of DSBs in these regions and their processing by the helicase-nuclease RecBCD (12, 13, 29) . RecBCD processes DNA ends starting from DSBs until it reaches a correctly oriented Chi site (*χ*, 5’-GCTGGTGG-3’, with the 3’-end facing the DSB). As was previously shown, DNA fragments produced during this processing are loaded into CbAgo with a preference for the 3’-ended strand. To visualize this effect, we calculated the ratio of reads originating from the plus and minus DNA strands in the *araC* and *lacI* loci *E. coli* genome (Fig. 3C). This analysis showed that DNA interference indeed led to a switch in the strand processing: the majority of guides were generated from the plus strand upstream of the gene position and from the minus strand downstream of the gene (*i*.*e*. from the 3’-ended strands facing the DSB). Furthermore, both the *araC* and *lacI* peaks were bordered by properly oriented Chi-sites (shown in green for the plus strand and in red for the minus strand in Fig. 3B). Both observations (the strand-specific pattern of DNA processing and the Chi-site dependence) are consistent with RecBCD-dependent processing of DNA at DSBs initiated by CbAgo within the homology regions in the *araC* and *lacI* loci (12, 13, 29).

To compare the efficiency of DNA interference across the analyzed plasmids, we measured the fraction of CbAgo-associated guide DNAs mapped within the genomic *lacI* peak in each strain. Since the Chi sites closest to the target genes were not sufficient to completely stop DNA processing, we selected several Chi sites upstream and downstream of the peaks, corresponding to visible drops in small DNA coverage, and calculated the number of reads within intervals between three pairs of surrounding sites (*χ*1, *χ*2, *χ*3, indicated in Fig. 3B and Fig. S4). This calculation showed that the number of reads originating from the *lacI* locus increased in the order C < S-A-< S+A-< S+A+ (Fig. 3D). Thus, sense transcription of the plasmid *lacI* copy (S+A-) increases processing of the chromosomal *lacI* locus, and additional antisense transcription of plasmid *lacI* (S+A+) further stimulates DNA interference. At the same time, the number of *araC*-related reads remains constant across all four samples. The data are consistent for the different intervals between Chi sites and are reproducible in two independent biological replicates (Fig. 3D, Fig. S4).

## Discussion

DNA interference is mediated by pAgo proteins that target homologous DNA loci using small guide DNAs, resulting in preferential processing of multicopy genetic elements (17). DNA interference parallels RNA interference mediated by eukaryotic Argonaute proteins, but in contrast to eukaryotes it occurs at the level of DNA and apparently does not involve RNA intermediates. While DNA interference has been described for several pAgos expressed in a heterologous *E. coli* host (12, 13, 29), it can probably occur in other microbial species and may play a role in horizontal gene transfer. Our previous studies demonstrated that inside cells pAgos are preferentially loaded with plasmid-derived guide DNAs and can use them to target chromosomal loci. This enables genome editing in *E. coli*, by promoting homologous recombination between plasmid and chromosomal sequences (29). It was shown that the efficiency of DNA interference depends on the length of the plasmid-chromosome homology region and can be enhanced by introducing DSBs in plasmid DNA, which stimulates generation of plasmid-derived guides (29).

In this work, we focused on studying DNA interference as a function of plasmid transcription. To elucidate whether transcription of a plasmid-encoded gene can stimulate processing of an identical chromosomal gene, we designed plasmids with a nontranslated copy of the *lacI* gene surrounded by strong terminators without promoters, containing a sense promoter, or containing sense and antisense promoters. We confirmed that the presence of a strong sense promoter ensured robust transcription of the *lacI* gene, which exceeded the basal level of chromosomal *lacI* transcripts by several orders of magnitude. Surprisingly, the sense T7A1 promoter also significantly activated antisense transcription of the *lacI* gene. This effect might result from re-initiation of transcription in the reverse direction by RNA polymerase upon encountering the downstream terminator. Indeed, single-molecule analysis recently demonstrated that RNA polymerase can turn around on the DNA template at terminators and start antisense RNA synthesis even in the absence of an antisense promoter (33). Addition of the strong antisense promoter P5N25 led to a moderate increase in the amount of antisense RNA, simultaneously decreasing the amount of sense RNA, probably as a result of head-on collisions of RNA polymerase molecules. Similarly, sense transcription decreased the amounts of antisense transcripts proximal to the antisense promoter. Therefore, this series of expression plasmids can potentially be used for studies of both RNA polymerase reversal at terminators and RNA polymerase collisions.

We expected that intense transcription of plasmid DNA could stimulate generation of plasmid-derived guide DNAs. Instead, mapping of CbAgo-associated small DNAs to the plasmid and genome revealed a two-fold decrease in the content of plasmid-derived guides when the plasmid contained *lacI* with one or two promoters, in comparison with control plasmids. The distribution of CbAgo-associated guides along the plasmid DNA did not reveal any specific peaks other than at the terminator positions. We concluded that active transcription of *lacI* did not enhance guide generation but rather decreased plasmid processing by an unknown mechanism. It should be noted that the plasmid copy number varied by less than twofold among the samples and these variations did not correlate with the amounts of plasmid guide DNAs. We speculate that strong transcription of plasmid genes may alter plasmid conformation or recruit additional proteins to the plasmid DNA, thereby limiting its processing by CbAgo.

To measure of the efficiency of DNA interference depending on plasmid transcription, we calculated the fraction of guide DNA reads mapped to the chromosomal regions around the target genes. This analysis showed that, despite the observed drop in the fraction of plasmid-derived guides, active transcription of the *lacI* plasmid gene indeed enhanced CbAgo-mediated DNA interference at the *lacI* locus. This effect was observed for the plasmid with the sense *lacI* promoter and was even stronger for the plasmid with bidirectional promoters. At the same time, genomic *araC* processing was the same in all samples, indicating that this effect is gene-specific. Accordingly, the level of *araC* mRNA was constantly low in all plasmid variants, and its transcription is unlikely to have a significant role in DNA interference.

We conclude that active plasmid *lacI* transcription enhances DNA interference at the corresponding chromosome locus but that this effect cannot be explained by enhanced loading of plasmid-derived guides into CbAgo. We therefore hypothesize that RNA itself can participate in the process of DNA interference. In particular, abundant *lacI* RNA transcripts may form specific interactions with the genomic *lacI* copy, generating R-loops, which may represent a better substrate for CbAgo-mediated processing. The detailed mechanism of this process will require further investigation.

Manipulating DNA interference efficiency is important for the development of pAgo-based gene editing technologies. We showed that DNA interference depends on the length of the homology region (29) and can be enhanced by transcription of the plasmid locus of homology (this study). Combining both characteristics may enhance processing of specific genomic target loci, without requiring the introduction of a DSB into the interference plasmid (29).

## Materials and methods

### Plasmids and CbAgo expression

The expression plasmid pBAD_CbAgo (12) was used as the backbone to introduce the lacI gene surrounded by strong terminators from both sides in the T-P- construct (BBa_T1001 + BBa_T1106 and BBa_T1006 + t0). Additional promoters were added to induce lacI transcription in the sense orientation (T7A1, T+P- construct) or in both directions (T7A1 + T5N25, T+P+ construct). Plasmids were transformed into chemically competent *E. coli* K-12 MG1655 cells, and transformants were selected on LB agar supplemented with ampicillin (100 μg/ml) and 1% glucose at 37 °C. Single colonies were transferred into liquid medium supplemented with ampicillin (100 μg/ml) and 1% glucose and grown overnight at 30 °C with shaking. For protein expression, 1 ml of the overnight culture was used to inoculate 1 L of LB medium equilibrated to room temperature. Cells were grown at 30 °C with aeration until the culture reached an OD600 of 0.3. Expression of CbAgo was induced by adding 0.1% arabinose, and the cultures were incubated for an additional 3 h. Following induction, six 1-ml aliquots were collected from each culture. The remaining culture volume was harvested by centrifugation at 7000 rpm, 4 °C for 10 min. Both the small and large cell pellets were flash-frozen in liquid nitrogen and stored at −70 °C.

### DNA isolation, qPCR and agarose gel electrophoresis

Total DNA was isolated from 1 ml culture aliquots using the Biolabmix extraction kit (D-Cells-50) according to the manufacturer’s instructions. The isolated DNA was used as a template for quantitative PCR (qPCR) to estimate relative plasmid copy number. qPCR was performed using primers specific to the plasmid-borne CbAgo and ampR genes. Amplification of the chromosomal 23S rRNA gene was used as an internal reference. Relative plasmid copy number was determined using the ΔCt method, where ΔCt = Cttarget gene − Ct23S. Primer sequences are listed in the Supplementary Table. Total DNA samples were additionally analyzed by 1% agarose gel electrophoresis with SYBR Gold DNA staining. Purified plasmids (with and without lacI) were included as a control, in both native and KpnI (NEB) linearized forms.

### RNA isolation, reverse transcription and RT-qPCR

Total RNA was isolated from 1 ml culture aliquots using the GeneJET RNA Purification Kit (Thermo Fisher Scientific) according to the manufacturer’s instructions. Residual genomic DNA was removed by DNase I treatment (NEB) following the manufacturer’s protocol. For strand-specific cDNA synthesis, each RNA sample was divided into several reactions and reverse-transcribed using the rpoB_R1 primer together with one of the following gene-specific primers: txint_plus_shortprod_cd_R, txint_plus_longprod_cd_R, txint_neg_short_cd_F, or txint_neg_longprod_cd_F. These primer combinations were used to generate cDNA corresponding to the rpoB transcript and to the short and long *lacI* transcripts from both the sense and antisense strands. Reverse transcription was performed using M-MLV reverse transcriptase (Evrogen) according to the manufacturer’s instructions. The abundance of long and short transcripts derived from the sense and antisense strands of the *lacI* gene, relative to the *rpoB* transcript, was determined by quantitative PCR (qPCR) using a qPCR master mix (Evrogen). The *rpoB* transcript was quantified using the rpoB_L1/R1 primer pair, while *lacI* transcripts were quantified using primer pairs targeting either the 5′ region (q2_start_F/R) or the 3′ region (q1_end_F/R) of the gene. Primers were designed using Primer-BLAST (34), and their amplification efficiencies were evaluated with the Thermo Scientific qPCR Efficiency Calculator.

To measure total level of gene expression levels, first-strand cDNA synthesis was performed using Maxima Reverse Transcriptase (Thermo Fisher Scientific) with random hexamer primers according to the manufacturer’s recommendations. Transcript levels of CbAgo, *ampR, lacI*, and plasmid-encoded *araC* were determined by RT-qPCR using gene-specific primers. For *araC*, one primer was designed within the plasmid backbone to ensure specific amplification of the plasmid-derived transcript. Expression levels were normalized to the chromosomal *rpoB* gene, which served as an internal reference.

### Western blot analysis

CbAgo expression was assessed by Western blotting using 10% gels and nitrocellulose membranes. Primary anti-His antibodies (Sigma H1029; 1:1000 dilution) were incubated overnight at 4 °C followed by 1 h incubation with peroxidase-conjugated anti-mouse secondary antibodies (Invitrogen A24512; 1:10,000 dilution). Proteins were visualized using SuperSignal West Atto Ultimate Sensitivity Substrate (Thermo Fisher Scientific) in a ChemiDoc XRS+ imaging system (Bio-Rad).

### Purification of CbAgo-associated small DNAs and preparation of sequencing libraries

All purification steps were performed at 4 °C. Cell pellets were resuspended in lysis buffer (40 mM Tris–HCl pH 7.9, 150 mM NaCl, 1 mM PMSF) and treated with lysozyme for 10 min on ice prior to ultrasonic disruption. The cell lysate was clarified by centrifugation for 10 min at 17,000g. CbAgo was pulled down using Talon metal affinity resin (Takara) charged with Co^2+^ (250 µl bead suspension per sample) for 1h at 4 °C with constant rocking. Beads were pelleted (300 g, 1 min), washed once with lysis buffer and three times with lysis buffer containing 10 mM imidazole, and CbAgo-DNA complexes were eluted with 500 µl lysis buffer supplemented with 300 mM imidazole. Eluted fractions were digested with Proteinase K (100 µg, 37 °C, 1 h) prior to nucleic acid extraction.

Nucleic acids associated with CbAgo were extracted with phenol–chloroform–isoamyl alcohol (25:24:1, pH 7.5–8.0) according to standard procedures. Briefly, samples were mixed with an equal volume of extraction buffer, centrifuged, and the aqueous phase was extracted with chloroform. Recovered aqueous fractions were ethanol-precipitated in the presence of glycogen and 30 mM sodium acetate (pH 5.0) either for 1 h in liquid nitrogen or overnight at −70 °C. Precipitates were collected by centrifugation (18,000 g, 30 min, 4 °C), washed with ice-cold 70% ethanol, air-dried, and resuspended in 20 µl of nuclease-free water. Size selection of small DNAs (approximately 14–25 nt) was performed by denaturing PAGE (19% polyacrylamide, 8 M urea, 1× TBE), with visualization on a Typhoon FLA 9500 scanner (GE Healthcare). The corresponding gel region was excised and incubated overnight at 20 °C with shaking (1,000 rpm) in 0.4 M NaCl. Gel debris was removed, and nucleic acids were ethanol-precipitated as described above and dissolved in 20 µl nuclease-free water.

Library preparation was performed using a bridged-ligation strategy (12) with the following Illumina-compatible adaptors:

5′-adaptor - 5′-GTTCAGAGTTCTACAGTCCGACGATC; (or long-5’-adaptor for second replica GTTCAGAGTTCTACAGTCCGACGATCAGGAGTCCCTAGTATGCATCGAATAGCCATCCCAATCGATATCGAGGAGTTTAAATATGG) 3′-linker - /5′P/TGGAATTCTCGGGTGCCAAGGAACTC/3′ddC/ bridge 1 - /5′AmMC6/CACCCGAGAATTCCANNNNNN/3′AmMO/ bridge 2 - /5′AmMC6/NNNNNNGATCGTCGGACTGTA/3′AmMO/ (or long bridge 2 for second replica /5AmMC6/NNNNNNCCATATTTAAACTCCTCGATATCGATTGGGATGGCTATTCGATGCATACTAGGGACTCCTGATCGTCGGACTGTA/3AmMO/).

For ligation, 20 µl samples were mixed with 4 µl 5× Rapid Ligation Buffer (Thermo Fisher), 1 µl of each adaptor or bridge (100 µM), and 800 U T4 DNA ligase (NEB), and incubated for 16 h at room temperature. Ligated products were separated by 19% denaturing PAGE and eluted as described above. Libraries were PCR-amplified using RP1 and TruSeq indexing primers with NEBNext Ultra II Q5 Master Mix. The number of PCR cycles was determined empirically based on analysis of PCR products on 6% native PAGE stained with SYBR Gold. Final libraries were excised from 6% native PAGE under blue-light illumination, eluted in 0.4 M NaCl, ethanol-precipitated, and sequenced on an Illumina NovaSeq 6000 platform (paired-end, 100-nt reads). For replicate 2, only read 2 was retained for downstream analysis.

### Analysis of CbAgo-associated small DNAs

All libraries were quality-checked using FastQC (v0.11.9). The 3′ adapter sequences were trimmed using cutadapt (v4.2), using the standard adapter for replica 1 and the long adapter for replica 2. Reads shorter than 14 nt and longer than 24 nt were discarded. Reads were aligned to the E. coli MG1655 reference genome (RefSeq: NC_000913.3), corresponding plasmids, using bowtie (v1.3.1) allowing zero mismatches (parameters: -v 0 -m 1). Uniquely aligned reads were sorted via samtools (v1.16.1). Potential multi-mappers that failed to align with the -m option were realigned using options: bowtie -a –best –strata -v 0 -m 10000. The number of reads for each multi-mapper was divided by the number of aligned sites. Genome arithmetic was done using bedtools (v. 2.30.0) using uniquely aligned reads. Small DNA coverage was expressed in RPKM (reads per kilobase per million mapped reads) as indicated in the figure legends. Reads from the plus and minus genomic strands were separated using samtools view –F/ -f 16; the coverage was calculated separately for each strand as described above.

The ratio between small DNAs mapped to the plus- and minus- strands was calculated in 1 Kb windows and plotted along the genome. For visualization, the ratio profiles were smoothed using a weighted moving average over 10 consecutive bins.

Chi sites were identified using a custom Python script that scanned the genome for the Chi motif 5′-GCTGGTGG-3′ on the plus strand and its reverse-complement 5′-CCACCAGC-3′ on the minus strand within specified genomic coordinates. Identified Chi site coordinates were used in subsequent analyses. Plots were generated in R using ggplot2.

To calculate small DNA enrichment around each target locus (*lacI* and *araC*), chromosomal intervals were defined by *χ*1, *χ*2, or *χ*3 pair of Chi sites flanking the gene (*araC*: *χ*1, 58070-132634; *χ*2, 48346-135116; *χ*3, 48250-137555; *lacI*: *χ*1, 260404-505095; *χ*2, 258767-506939; *χ*3, 250445-510618). Uniquely aligned reads mapping within these intervals were summed and normalized to the total number of mapped reads in the respective library, giving a normalized enrichment value for each window size (Fig. 3D, S4).

Genome-wide and plasmid coverage profiles were derived from a combined set of uniquely aligned and multi-mapped reads. To account for reads aligning to multiple genomic locations, the contribution of each multi-mapped read was equally partitioned across all of its alignment sites, with each site receiving a fractional value of 1/n, where n is the number of positions that read mapped to. The merged coverage was normalized to RPKM and computed using a custom Python script (Fig. 3A, S3). For IGV visualization, uniquely aligned and multi-mapped reads were merged without fractional weighting and displayed as standard genome browser tracks (Fig. 2D, S2).

## Supporting information

and its Supplementary Information

## Funding

This study was supported by the Ministry of Science and Higher Education of the Russian Federation (topic no. FFEW-2024-0009 to DG, analysis of the effect of locus transcription on DNA interference) and the Russian Science Foundation (grant no №24-44-00107 to AK, analysis of plasmid gene expression and plasmid amount depending on CbAgo).

## Acknowledgements

Analysis of western-blot was performed using the equipment of IGB RAS facilities supported by the Ministry of Science and Higher Education of the Russian Federation. We thank Leonid Kilstin for help with S-A- construct cloning.

## Conflict of interest

The authors declare no conflict of interests.

## Author contributions

Baira Godneeva: data curation, formal analysis, investigation, visualization, writing – review and editing. Vladimir Panteleev: data curation, formal analysis, investigation. Yana Raeva: data curation, formal analysis, investigation, visualization, writing – review and editing. Andrey Kulbachinskiy: conceptualization, supervision, funding acquisition, writing – original draft. Daria Gelfenbein: conceptualization, project administration, supervision, methodology, funding acquisition, writing – original draft.

## Data availability

All data supporting the findings of this study are available within the paper and its Supplementary Information. The smDNA sequencing datasets generated in this study are available from the Sequence Read Archive (SRA) database under accession numbers PRJNA1531282.

## Notes

https://www.ncbi.nlm.nih.gov/sra/?term=PRJNA1531282

### Competing Interest Statement

The authors have declared no competing interest.

