## Supplementary material for "Transcription affects Argonaute-mediated DNA interference": and its Supplementary Information

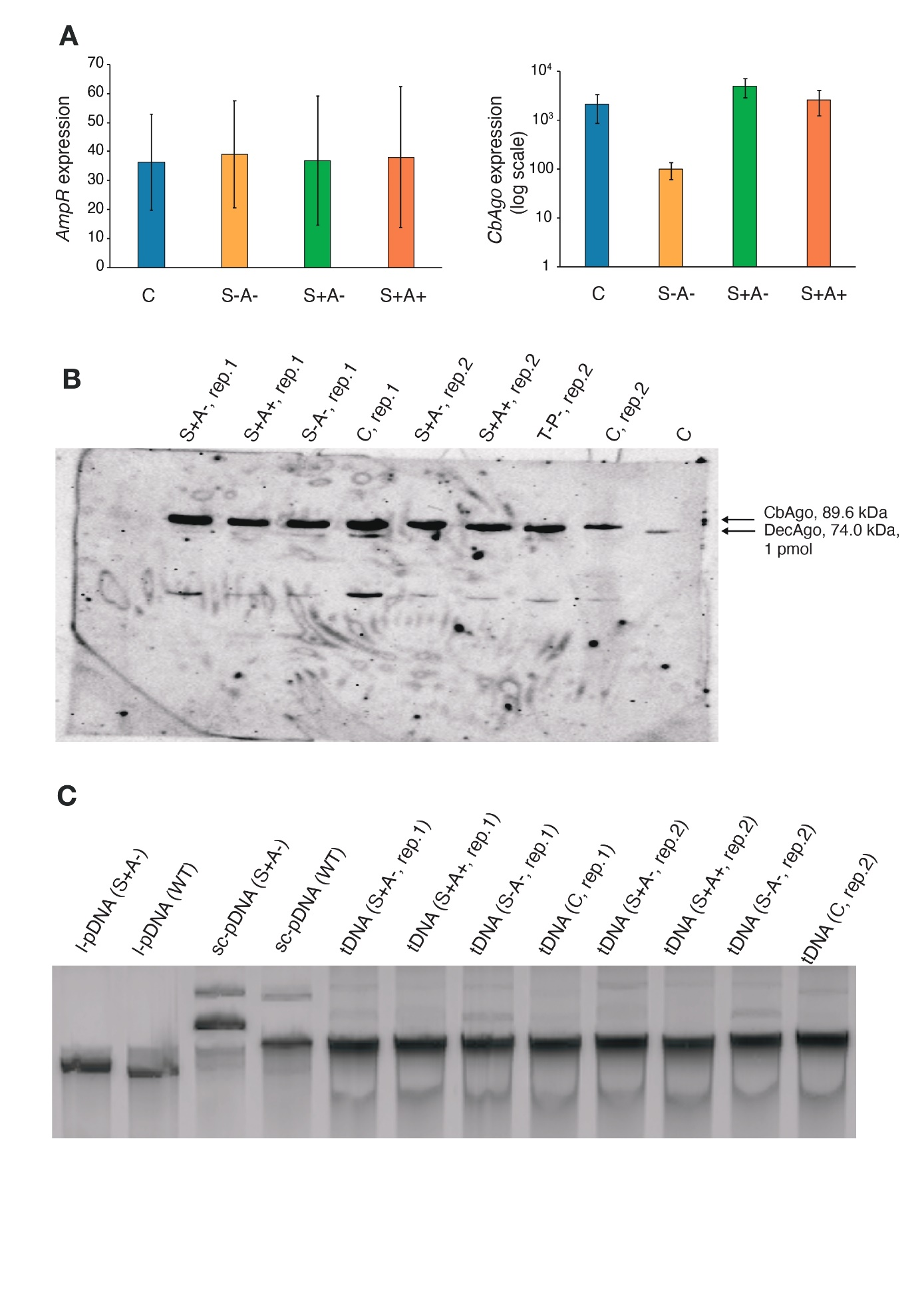

Fig. S1. Samples characteristics depending on *lacI* expression from plasmid DNA. A. Plasmid ampR and CbAgo mRNA levels normalized to the *rpoB* gene transcription. B. Western blot with anti-His6 antibodies, detecting CbAgo for samples from both replicas. C. Agarose gel electrophoresis of total DNA purified from all samples (C, S-A-, S+A-, S+A+) in two replicas (rep.1, rep.2). Plasmid DNA in native (sc, supercoiled) and linearized (l) states, with and without the *lacI* gene (S+A- and C), was used as a marker. Genomic DNA co-migrates with supercoiled plasmid DNA lacking the *lacI* gene.

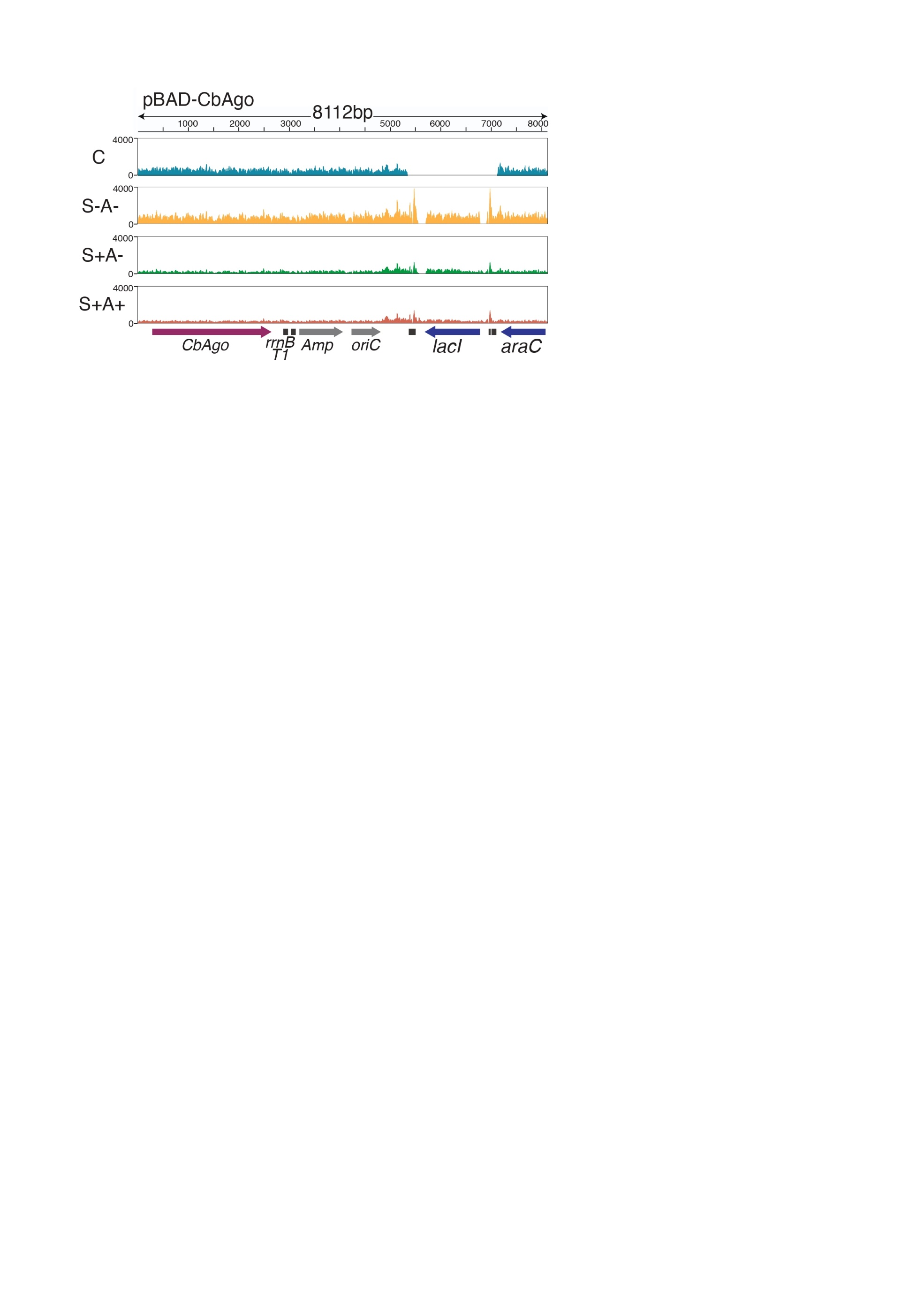

Fig. S2. Second replica for plasmid analysis of distribution of CbAgo-associated small DNAs, visualized by IGV.

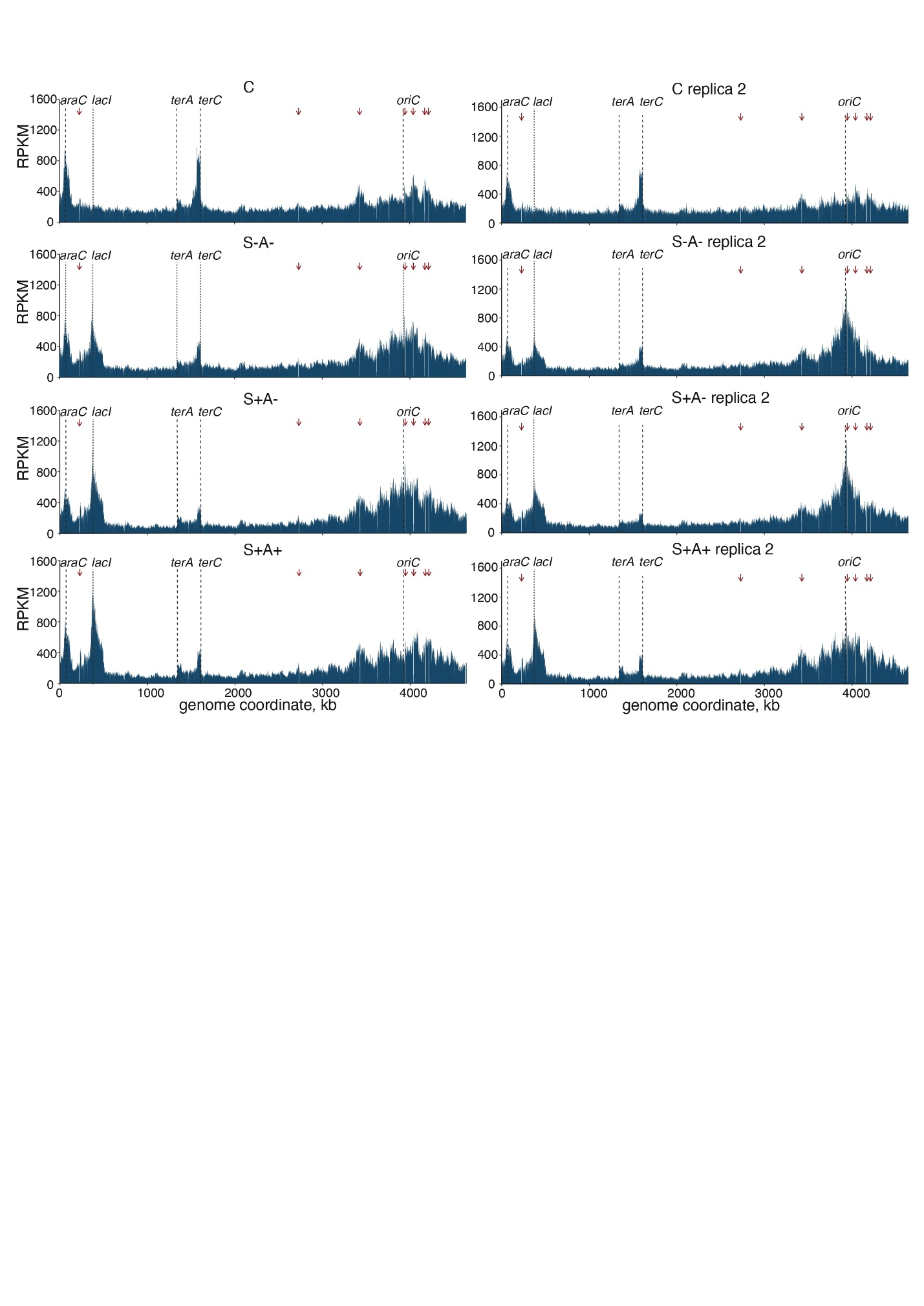

Fig. S3. Whole-genome profiles of CbAgo-associated small DNAs for all samples. OriC, ter-sites, *lacI*, and *araC* genes are indicated; rRNA operons are marked with red arrows.

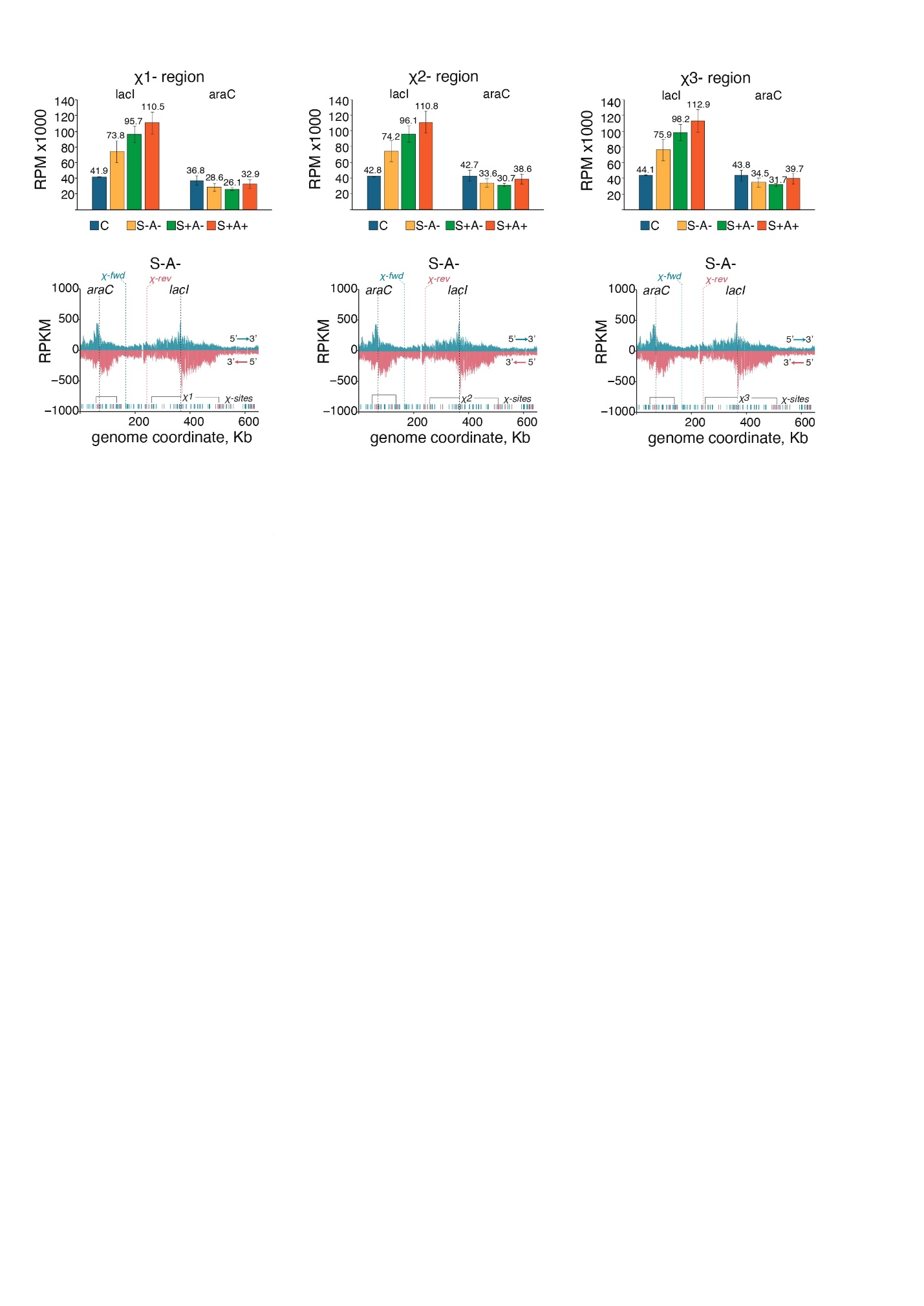

Fig. S4. Calculation of *araC*- and *lacI*-derived reads between different Chi-sites windows.
